# Reusable robotic microdrive for silicon neural probes

**DOI:** 10.64898/2026.12.23.776513

**Authors:** Nicholas Paleologos, Mihály Vöröslakos, Sidney Rafilson, György Buzsáki, Mladen Barbic, Ophir M. Auslaender

**Author notes:** These authors contributed equally (Nicholas Paleologos, Ophir M. Auslaender).

## Abstract

**Background:** Extracellular electrophysiology with silicon probes enables large-scale single-neuron recording but remains costly, limiting accessibility. Moreover, tissue injury from manual probe advancement during typical insertion strategies can impact signal quality and unit yield.

**New method:** Here we present a miniature light-weight reusable robotic microdrive (μDrive) that positions a silicon probe with automated, micrometer-step control using an inchworm piezoelectric mechanism. We implanted the μDrive in a freely moving mouse, recording from neocortex and dorsal hippocampus across eleven sessions. Subsequently, we recovered the device, cleaned the probe, and successfully reimplanted the μDrive in a freely moving rat.

**Results:** In the neocortex, the probe reliably captured UP/DOWN slow oscillation states and high single-unit density. In the hippocampus, during sharp wave-ripple (SPW-R) oscillations, laminar current-source density (CSD) analysis and multiunit activity (MUA) provided convergent electrophysiological confirmation of pyramidal layer targeting across days. Changes in SPW-R-triggered CSD and MUA depth profiles tracked daily progression of the probe across hippocampal layers.

**Comparison with existing methods:** This study expands on previous work combining the robotic μDrive with tetrodes and glass pipettes by demonstrating its compatibility with silicon probes. We also validate our electrode positioning with well-established electrophysiological markers, showing high convergence with the expected displacement from benchtop calibrations.

**Conclusions:** Our findings indicate that the robotic μDrive offers a tractable platform for high-yield chronic electrophysiology with silicon probes.

## Introduction

Silicon probes are becoming the gold standard in extracellular electrophysiology, enabling simultaneous recording from hundreds of neurons across multiple brain regions in behaving animals (Royer et al. 2010). Despite their broad adoption, silicon probes remain expensive, creating a practical barrier to widespread use. Methods for recovering and reusing probes after experiments have therefore been developed for both conventional silicon probes (Chung et al. 2017; Michon et al. 2016; Vöröslakos et al. 2021a) and Neuropixels probes (Bimbard et al. 2025; Jun et al. 2017; Luo et al. 2020).

A well-recognized limitation of chronically implanted rigid probes is the progressive loss of single units, often apparent within the first few days of recording (Luo et al. 2020; Bimbard et al. 2025). This decline is driven by tissue response at the electrode-tissue interface (including hemorrhage, edema, and neuroinflammation), which physically displaces viable neurons away from the electrode surface, often beyond the range of detectability. Because extracellular action potentials are reliably detectable only within approximately 100 μm of a recording site (Buzsáki et al. 2012; Siegle and Steinmetz 2026), even modest displacement can produce apparent unit loss. Notably, when probes are implanted with precise alignment and minimal trauma, long-term stable recordings are achievable (Schoonover et al. 2021), suggesting that the extent of tissue disruption during insertion is a key determinant of chronic recording quality.

An alternative strategy is to mount the silicon probe on a movable microdrive (μDrive), enabling repositioning into fresh, minimally reactive tissue after the initial inflammatory response has subsided. This approach yields higher single-unit counts per session and allows successive sampling from independent neural populations within the same animal over weeks (Vandecasteele et al. 2012; Brosch et al. 2021). These benefits are further amplified by motorized drives, which minimize experimenter-induced mechanical disturbance, since manual screw-turning can itself cause micro-damage and acute unit loss. On the other hand, controlled motor advancement allows slow, precise, and reproducible probe movement and relatively high single-unit yield (Fiáth et al. 2019). μDrive-based and fixed chronic implantation approaches are therefore complementary, rather than competing: the former maximizes single-unit yield by repeatedly sampling fresh tissue, while the latter maximizes spatial coverage and population-level simultaneity.

The inchworm-type robotic μDrive, originally developed by Smith et al. (2022), uses a piezoelectric actuator and a thermally controlled wax-clamp mechanism. This device has been previously used to achieve stepwise movement of multiple parallel tetrodes and glass pipettes with micrometer precision in vivo (Smith et al. 2022). Here, we adapt the μDrive to accommodate multi-shank silicon probes and demonstrate its utility for long-term recordings in freely moving mice and rats. Following multi-week recordings in a mouse, the μDrive was recovered and successfully reused in a rat. Recording quality was benchmarked against established electrophysiological markers of neocortical and hippocampal circuit function and organization, including slow oscillation UP/DOWN states, sharp wave-ripple (SPW-R) events, and layer-specific laminar current-source density (CSD) profiles.

## Methods

### Robotic μDrive assembly

The μDrive is comprised of a flexure, two resistive coils, a piezoelectric stack (“piezo”; ThorLabs PK4DLP2, <$40), a 20-mil pin (Grainger 39UF26, <$5, cut to length), and a shuttle (Fig. 1). The flexure is attached with a a 000-120 screw (McMaster-Carr, 91794A692, <$3) to a base. The resulting device weighs less than 1 g, including wires and a connector. The base, flexure, and shuttle are 3D printed on a Boston Micro Fabrication S140. After hand-winding the heater coils from 2 mil NiCr wire (Pelican Wire, 2143N60HML) and inserting them into tight-fitting polyimide tubes (MicroLumen 260-I), we mount the coils on printed circuit board (PCB) tabs (custom-made by JLCPCB, ≈$1 each), which we attach to the flexure using high-temperature epoxy (EPO-TEK 353ND from Thorlabs, <$10 per packet). After mounting the piezo into the flexure, we thread the pin through the mounted coils. We then run electrical current through the coils to heat them and apply wax (Docosane, Sigma-Aldrich 134457-25G, <$80) where they meet the pin. As a result, the wax melts and is whisked into the space between each coil and the pin. The shuttle is then attached to the pin.

**Figure 1.**
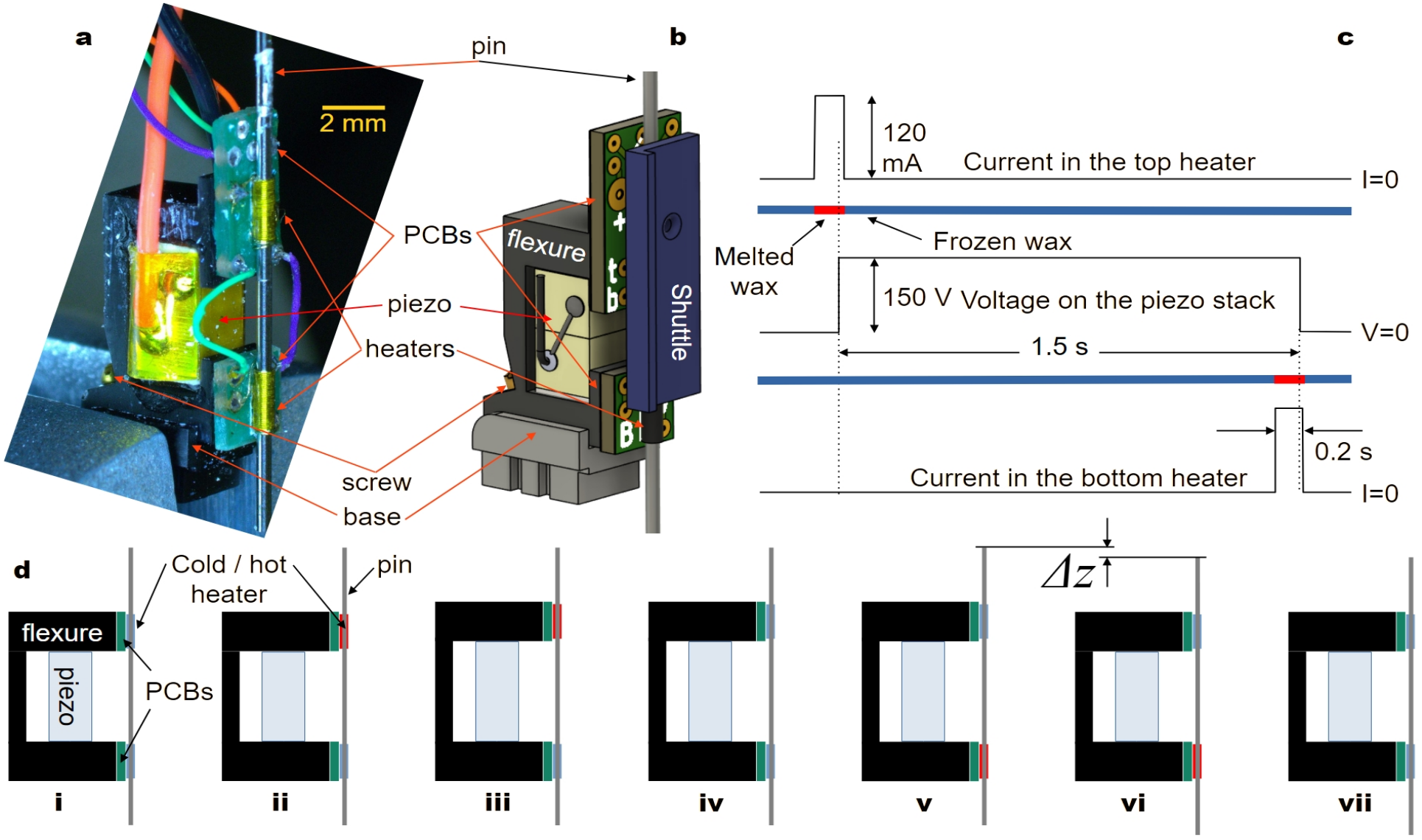
Robotic μDrive. **(a)** Photo of the μDrive and **(b)** associated sketch that consists of a removable base, a flexure, two resistive coils mounted on PCB tabs, a piezoelectric stack (piezo), a pin, and a shuttle. The silicon probe is later attached to the shuttle, which can be customized based on the probe’s backend. **(c)** Depiction of the control signals and **(d)** their outcome for a downward step: (i-vii) the signals sent to the various elements. First, current is sent to the top heater. After the wax melts, the piezo is energized. This causes the upper arm of the flexure to slide along the pin, which the lower arm holds in place. Once the upper coil is de-energized, the wax cools and the pin is held fast by the upper arm. At this point, a current pulse is sent to the lower heater. Once the wax in the heater melts, the piezo is de-energized so it contracts and pulls the pin down. Next, the bottom heater is turned off. The result is the configuration we started with but with the pin lower by Δz than the starting position. To move the pin up, we reverse the order of pulses sent to the heaters.

### μDrive movement control

Movement control follows the scheme presented in Smith et al. (2022), as shown in **Fig. 1**. In this scheme, we achieve motion of the pin by driving the piezo while the wax in one of the coils is melted. Once the piezo is done moving, the pin is held in place by the solidified wax. With the pin static, the wax in the other coil is melted, and the piezo is reset. After this, the wax is allowed to solidify, and the system is ready for the next step. By selecting which coil is heated first, we select the direction of motion. Our experience with three devices, such as the device reported here, indicates that the μDrive very durable and capable of performing many thousands of steps without failure. In the absence of geometric constraints, the range of motion is given by the length of the pin. In the device used for the current study (Fig. 1), this range is 2.5 mm.

We control the coils with an eval-board that was originally designed to control the currents used to drive light emitting diodes (LEDs) (TLC59116EVM-390, ≈$130 on Mouser). To be able to run enough current we replace three of the resistors (R3≈R4≈R4≈1 kΩ, as listed in the datasheet for the eval-board) by resistors with lower resistance (R3’≈R4’≈R5’≈160 Ω). This board is interfaced by I2C from an Arduino Mega board (<$50). We also use the Arduino board to generate a voltage profile to drive the piezo. The voltage is amplified to 0 - 150 V using an amplifier (e.g. a Thorlabs KPC101, ≈$1000, though cheaper solutions exist). The user controls all of this through a computer running a GUI, which we have created in Python using PyQt.

### Animals and surgery

One mouse (adult male C57BL/6, 26 g) and one rat (adult male Long Evans, 360 g) were kept in a vivarium on a 12 hr light/dark cycle and were housed two per cage before surgery and individually thereafter. All experiments were approved by the Institutional Animal Care and Use Committee at New York University Medical Center. Animals were handled daily and accommodated to the experimenter before the surgery and behavioral recording. Atropine (0.05 mg/kg, s.c.) was administered after isoflurane anesthesia induction to reduce saliva production. Body temperature was monitored and kept constant at 36–37 °C with a DC temperature controller (TCAT-LV; Physitemp, Clifton, NJ). Stages of anesthesia were maintained by confirming the lack of a nociceptive reflex. The skin of the head was shaved, and the surface of the skull was cleaned by hydrogen peroxide (2%). A custom 3D-printed baseplate (Form2 printer, FormLabs, Sommerville, MA; Vöröslakos et al. 2021b) was attached to the skull using C&B Metabond dental cement (Parkell, Edgewood, NY). The location of the craniotomy was marked and a stainless-steel ground screw was placed above the cerebellum. A high-density silicon probe (ML Precision, L11, Ann Arbor, MI) was attached to the robotic μDrive and implanted into the parietal cortex (mouse: 2.5 mm posterior from Bregma and 1.5 mm lateral to midline, rat: 3.8 mm posterior from Bregma and 2 mm lateral to midline) and a protective cap was built around the probe (copper mesh in the mouse and 3D printed plastic cap in the rat (Vöröslakos et al. 2021b). The animals received ketoprofen (5.2 mg/kg, s.c.) at the end of the surgery and on the following two days. The animals recovered at least 5 days prior to experiments. The electrophysiology data was digitized at 20000 samples/s using an RHD2000 recording system (Intan Technologies, Los Angeles, CA). The number of recorded sessions from cortex and hippocampus is summarized in **Table 1**. Animals were recorded in their homecage.

**Table 1.** Summary of recording sessions in mouse and rat. We collected 11 sessions in a freely moving mouse and 2 sessions in a freely moving rat.

| **Session** | **# of day** | **Brain region** | **# of single units** | **# of single units / ch** | **µDrive movement** | **Species** |
|---|---|---|---|---|---|---|
| 1 | 1 | Cortex | 56 | 2 | 20 steps | Mouse |
| 2 | 2 | Cortex | 40 | 1.4 | 20 steps | Mouse |
| 3 | 2 | Cortex | 28 | 1 | 20 steps | Mouse |
| 4 | 3 | Cortex | 26 | 0.9 | 20 steps | Mouse |
| 5 | 3 | Cortex | 31 | 1.1 | 20 steps | Mouse |
| 6 | 4 | Corpus callosum | 12 | 0.42 | 20 steps | Mouse |
| 7 | 5 | CA1 | 32 | 1.1 | 20 steps | Mouse |
| 8 | 6 | CA1 | 28 | 1 | 40 steps | Mouse |
| 9 | 7 | CA1 | 52 | 1.85 | 40 steps | Mouse |
| 10 | 8 | CA1 | 59 | 2.1 | 20 steps | Mouse |
| 11 | 16 | CA1 | 50 | 1.78 | NA | Mouse |
| µDrive removed, cleaned, and reimplanted |  |  |  |  |  |  |
| 1 | 1 | Corpus callosum | NA | NA | 20 steps | Rat |
| 2 | 2 | CA1 | NA | NA | NA | Rat |

### Quantification and statistical analysis

#### Sleep state scoring

Brain state scoring was performed as described in a previous study (Watson et al. 2016). In short, spectrograms were constructed with a 1-s sliding 10-s window fast Fourier transform of 1250 Hz data at log-spaced frequencies between 1 Hz and 100 Hz. Three types of signals were used to score states: broadband LFP, narrowband high-frequency LFP and electromyogram (EMG) calculated from the LFP. For broadband LFP signal, principal component analysis was applied to the Z-transformed (1–100 Hz) spectrogram. The first principal component in all cases was based on power in the low (32 Hz) frequencies. Dominance was taken to be the ratio of the power at 5–10 Hz and 2–16 Hz from the spectrogram. All states were inspected and curated manually, and corrections were made when discrepancies between automated scoring and user assessment occurred.

#### Sharp wave-ripple (SPW-R) detection and properties

SPW-Rs were detected from manually selected channels located in the center of the CA1 pyramidal layer. Broadband LFP was bandpass-filtered between 130 and 200 Hz using a third-order Chebyshev filter, and the normalized squared signal was calculated. SPW-R peaks were detected by thresholding the normalized squared signal at 5×SDs above the mean, and the surrounding SPW-R start and end times were identified as crossings of 2×SDs around this peak. SPW-R duration limits were set to be between 20 and 200 ms. An exclusion criterion was provided by manually designating a ‘noise’ channel; events detected on this channel were interpreted as false positives (e.g., EMG artifacts). The ripple detection quality was visually examined by superimposing the detected timestamps on the raw LFP traces in the NeuroScope2 software suite (Petersen et al. 2021). To track ripple-associated changes in spectral features and laminar profiles across sessions, the same middle channel from each shank (channel 5) was used for ripple detection; unique, non-overlapping events identified across each reference channel were combined for all subsequent ripple-triggered analyses.

#### Ripple-triggered current-source density

For each session, peri-ripple LFP snippets (± 100 ms centered on ripple peaks) were extracted from all channels and averaged across events. Current-source density (CSD) was computed from the event-averaged LFP via the second spatial derivative across channels along each shank. To track probe advancement across sessions, the CSD value at the ripple peak (t = 0) was extracted for each channel and session, yielding a channel-by-session matrix per shank. Matrices were normalized globally across all shanks and sessions to the range [-1, 1] by the maximum absolute value, allowing direct comparison of sink/source positions and intensities between recordings.

#### Peri-ripple power spectral density

Per-channel peri-ripple power spectral density (PSD) was computed at the ripple detection site (channel 5) from each shank for all sessions. LFP snippets aligned to ripple peaks (± 0.5 sec) were extracted directly from the broadband LFP. Each snippet was treated as a single segment for spectral estimation via the multitaper method (Slepian/DPSS tapers; time-bandwidth product NW = 3, 5 tapers; spectral resolution of 2 x NW/T = 6 Hz over a 1 sec window). Per-event spectra were then averaged across events to produce one PSD per session. Spectra were 1/f-normalized via the FOOOF toolbox (Donoghue et al. 2020) (aperiodic mode = fixed, peak width limits = [2, 15] Hz, max number of peaks = 8, min peak height = 0.05, peak threshold = 2). The whitened spectrum was computed as the residual log_10_ (power) – log_10_ (aperiodic fit). Each session’s whitened spectrum was then z-scored across its frequency axis so that peak prominence in the ripple band (150-250 Hz) is comparable across sessions despite session-to-session differences in absolute power related to changes in impedance or tissue conductivity. Separately, raw ripple-band (150-250 Hz) power was also quantified per channel by bandpass-filtering each LFP snippet (4^th^ order Butterworth, applied via the *filtfilt* MATLAB function), computing the analytic envelope via the Hilbert transform, and locating the peak envelope within ± 15 ms of the ripple peak timestamp as determined from the detection algorithm above.

#### Neocortical ‘UP’ and ‘DOWN’ state detection

DOWN state detection was performed as described in the study by Swanson et al., 2025. Briefly, MUA extraction was implemented via the following steps: First, a user-specified channel from the raw binary file in the region of interest was band-pass filtered in the 500 to 5000 Hz frequency range. Then the estimated EMG from the LFP was used to replace EMG-related artifacts with ‘NaN’ values. MUA was then normalized between 0 and 1 within each session. If the distribution of the log-transformed MUA values is significantly bimodal, the trough of this bimodal distribution is identified, and anything above this threshold is regarded as an UP state, while anything below is considered a DOWN state (Swanson et al. 2025).

#### Unit isolation and classification

Putative single units were first sorted using Kilosort-1 (Pachitariu et al. 2016) and then manually curated using Phy (https://phy.readthedocs.io/en/latest/). Single-unit isolation quality was assessed with three measures. Isolation distance and L-ratio (Schmitzer-Torbert et al. 2005) were computed for each manually curated unit from the principal-component features exported by Kilosort (first three PCs on each unit’s nearest channels); because these feature files are indexed by the original sorting templates, spikes from merged clusters were projected onto a common set of channels before computing the Mahalanobis distances. Refractory-period violations were quantified as the fraction of inter-spike intervals shorter than 2 ms. Across 11 sessions (n=414 putative single units), the median isolation distance was 100.7 (IQR 88.6– 114.5), median L-ratio 0.43 (IQR 0.18–0.97), and median refractory-period violation 0.21% (IQR 0.07– 0.40%). Cells were classified into three putative cell types: narrow interneurons, wide interneurons, and pyramidal cells. Interneurons were selected by 2 separate criteria; narrow interneurons were assigned if the waveform trough-to-peak latency was less than 0.425 ms. Wide interneuron was assigned if the waveform trough-to-peak latency was more than 0.425 ms and the rise time of the autocorrelation histogram was more than 6 ms. The remaining cells were assigned as pyramidal cells (Petersen et al. 2021).

#### Data analysis

Data analysis was performed using custom software written in MATLAB (MathWorks) and adapted from the Buzsaki Lab code repository (https://github.com/buzsakilab/buzcode).

## Results

### Recoverable robotic μDrive

The μDrive is composed of six main components: (1) base, (2) flexure, (3) two resistive coils, (4) a piezoelectric stack (“piezo”), (5) a pin, and (6) a shuttle. As depicted in **Fig. 1**, the overall shape is given by the flexure, which is mounted to the base and secured with a screw. This frame holds the piezo, as well as two PCB tabs, each of which holds a coil. The corresponding voltage on the piezo and the heater current-timing sequence of the μDrive stepping operation are shown in **Fig. 1c**. The principle of operation is shown in more detail in Fig. 2 in Smith et al. (2022).

**Figure 2.**
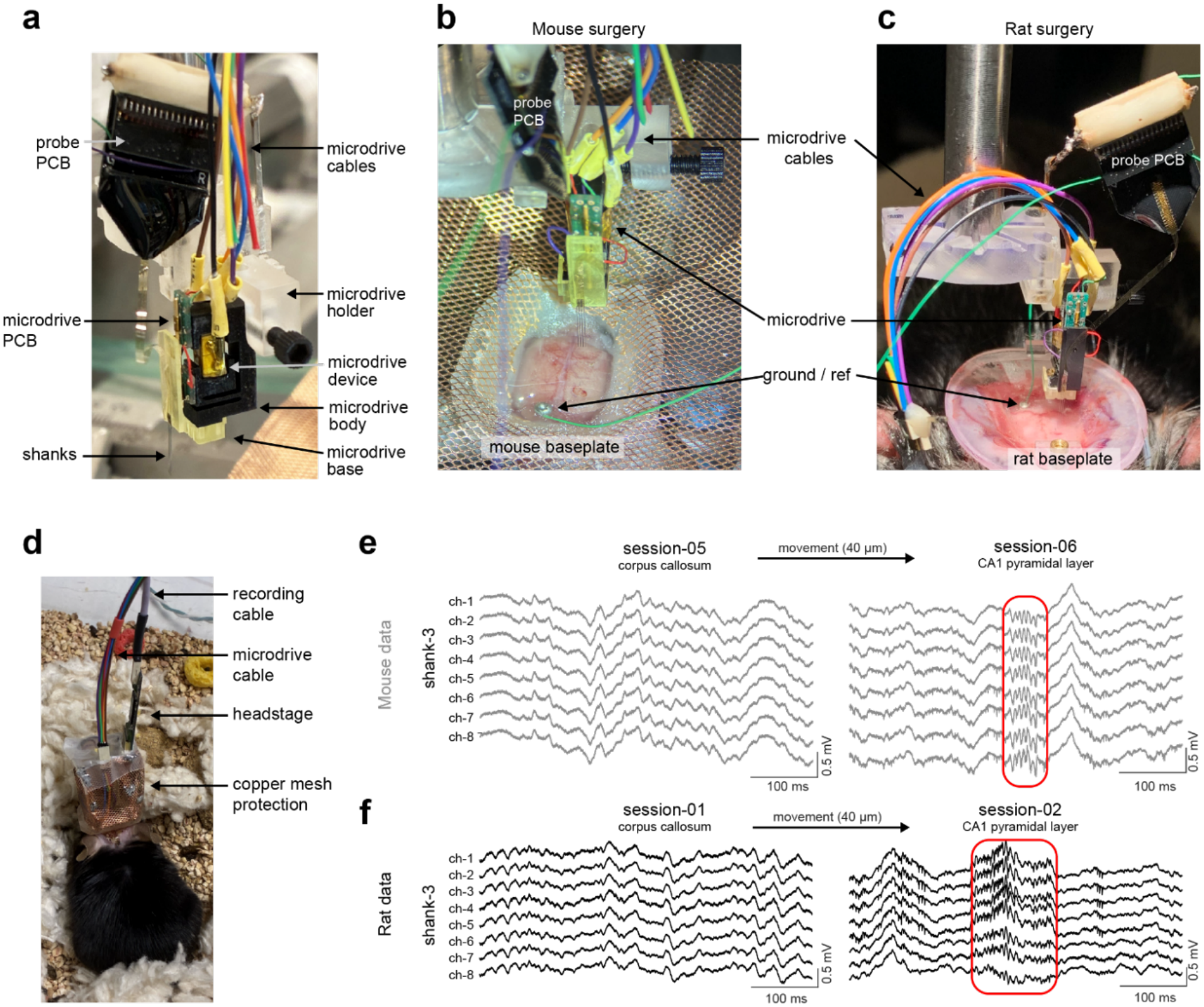
Implantation of the μDrive in a mouse and rat. **(a)** The μDrive mounted on a stereotactic frame using a custom holder. A 32-channel, 4-shank silicon probe is attached to the shuttle. The μDrive base cemented to the skull of **(b)** a mouse and **(c)** a rat. A ground screw is placed over the cerebellum in both animals. A copper mesh cap protects the implant in the mouse (b); a 3D-printed plastic cap is used in the rat (c). **(d)** Mouse freely moving in its homecage with the recording cable and head-mounted preamplifier connected. **(e, f)** Representative broadband LFP traces in the mouse (e) and rat (f). Left: recordings from the corpus callosum showing no spiking activity. Right: following μDrive advancement into the CA1 pyramidal layer, robust spiking and SPW-R oscillations are present (red box).

### Control of the robotic μDrive

We designed a custom-built controller system with a graphic user interface (GUI) to allow us to control the μDrive. At the core of the system is a custom PCB which we use to control a current driver board and a voltage amplifier. The former drives the heaters and the latter drives the piezo. Control is achieved through an Arduino Mega board, which we used to send signals to the current driver board and to the piezo. The Arduino Mega board is controlled from a PC running PyQt code.

#### Implantation of robotic μDrive in rodents

A 32-channel, 4-shank silicon probe was attached to the μDrive and implanted in a male mouse targeting the parietal cortex superior to the dorsal hippocampus (**Fig. 2a, b**). We recorded 11 sessions spanning the neocortex, corpus callosum, and dorsal hippocampus (**Table 1**). The μDrive was then recovered, cleaned, and reused in a male rat (**Fig. 2c; Table 1**): the probe shanks were soaked in Tergazyme (1%) for several hours and rinsed in distilled water, and a new base was attached to the probe prior to re-implantation. All recordings were conducted with the animal freely moving in its homecage (**Fig. 2d**). Probe advancement through tissue was confirmed by tracking the transition from the corpus callosum (a white matter structure lacking detectable single-unit spiking activity) to the CA1 pyramidal layer of the hippocampus, identified by the emergence of robust multi-unit firing and characteristic SPW-R oscillations (**Fig. 2e, f**).

### Single-unit quality in neocortex

The probe was initially implanted at approximately 700 μm below the brain surface, targeting putative layers 3-4 of the parietal cortex. Because the probe can shift slightly after implantation, we used characteristic local field potential (LFP) signatures of non-rapid eye movement (NREM) sleep to confirm recording depth. During NREM sleep, neocortical activity is dominated by slow oscillations, manifesting as alternating periods of synchronized spiking (UP states) and near-silence (DOWN states) (**Fig. 3a**, top; Steriade et al. 1993). These UP/DOWN alternations were clearly reflected in multi-unit spiking activity (**Fig. 3a**, bottom), confirming placement in active neocortical tissue. In the first session, we isolated 56 putative single units (**Fig. 3b**), with firing rates increasing markedly during DOWN-to-UP state transitions (**Fig. 3c**). One or two homecage sleep sessions were recorded each day, and the μDrive was advanced 20 steps (2.4 μm/step) between sessions (**Table 1**). Over successive sessions, unit yield and waveform amplitude both declined while the relative noise level remained stable (**Fig. 3d**), consistent with increasing electrode-soma distances as the probe advanced into the corpus callosum.

**Figure 3.**
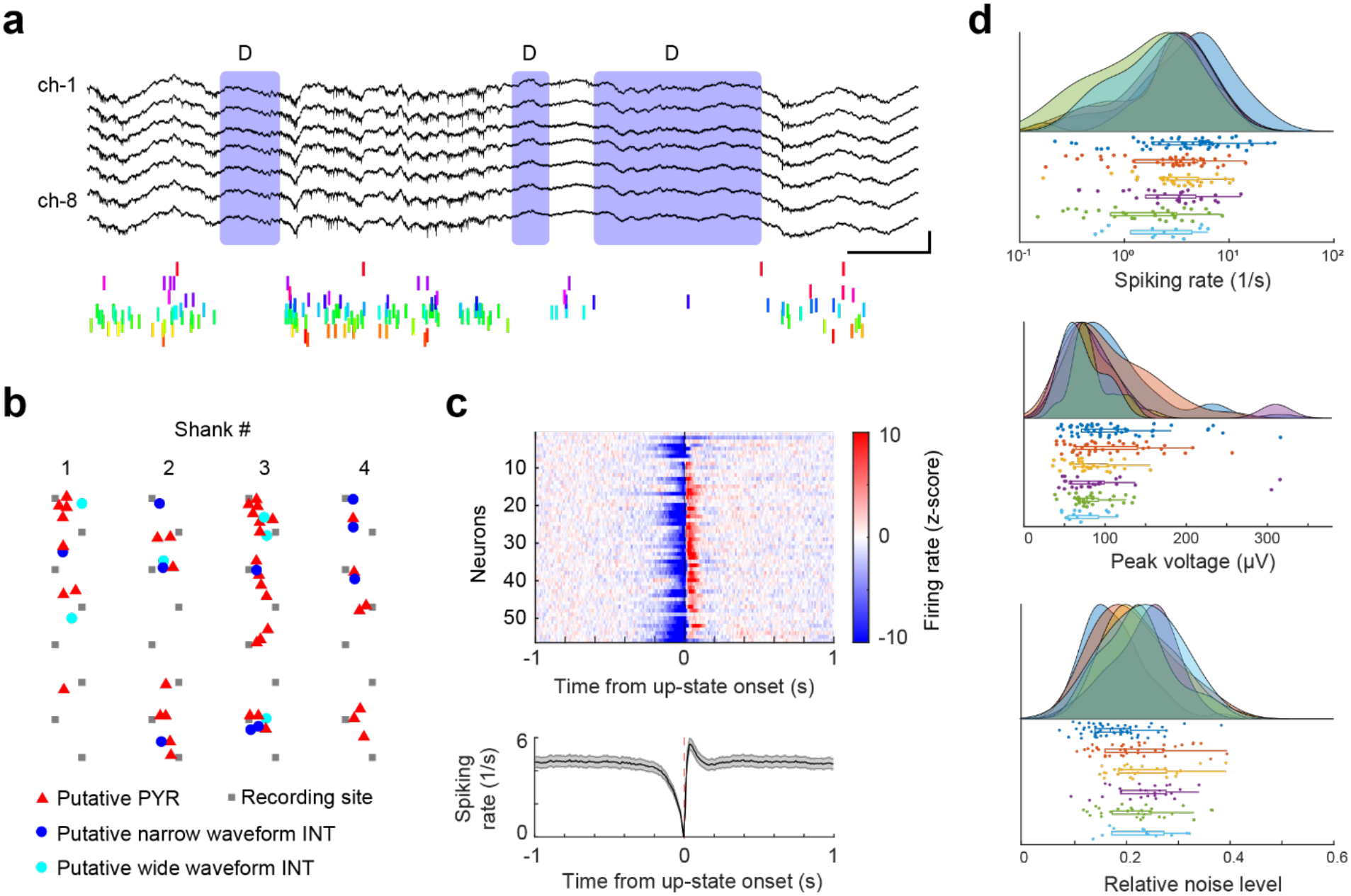
Neocortical recordings in a freely moving mouse using the robotic μDrive. **(a)** Wide-band (0.1–7500 Hz) recording from the neocortex of a sleeping mouse. Top: LFP traces from shank 4 (functional channels shown). Scale bars: 100 ms, 100 μV. Blue boxes indicate DOWN states (periods of neuronal silence). Bottom: spiking raster of putative single units (each color = one unit). **(b)** Probe layout with putative soma locations of recorded neurons (n = 40 putative pyramidal cells, 10 narrow interneurons, 6 wide interneurons). **(c)** Firing rate modulation by slow oscillation states. Top: peri-event time histograms for each putative single unit, aligned to DOWN-to-UP transitions (one row per neuron). Bottom: mean ± SEM population firing rate around DOWN-to-UP transitions (n = 56 neurons). **(d)** Multi-session recording quality metrics across 6 sessions (n = 193 neurons total). From top to bottom: firing rate, waveform amplitude (trough-to-peak), and relative noise level (waveform SD normalized to waveform amplitude).

### Quantification of movement based on electrophysiological markers

Once the unit count decreased in the cortex, we further advanced the probe to record from dorsal CA1 of the hippocampus. The pyramidal layer of the CA1 was identified by well-established physiological markers (Mizuseki et al. 2011; Paleologos et al. 2025). SPW-Rs are characterized by: (1) high-frequency oscillations (“ripples”) with peak power in the mid-pyramidal layer, characterized by a prominent current source driven by local pyramidal-interneuron interactions (Stark et al. 2014); and (2) a low-frequency sharp wave component in the stratum radiatum, immediately below the CA1 pyramidal layer, reflecting synchronous excitatory inputs (current sink) from CA3 pyramidal cells (Buzsáki 2015). This characteristic CSD pattern was used to establish the relative positioning of the 4-shank silicon probe on different recording days (**Fig**. 4**a**). The CA1 pyramidal layer, marked by a large current source during SPW-R events, was traversed by each shank on different recording days (**Fig. 4b**,**c**), consistent with the curvature of the CA1 pyramidal layer in the coronal plane of the dorsal hippocampus (Amaral and Witter 1989). Spectral analysis revealed a clear increase in ripple-band (150–250 Hz) power aligned to SPW-R events, with a peak localized near the pyramidal cell layer (**Fig**. 4**d-e**). Across multiple sessions and shanks, ripple power was highest around the mid-pyramidal layer and decreased with distance from it (**Fig**. 4**f**). These findings confirm reliable targeting of the CA1 layer and reproducible recording quality across sessions within an animal. Separation-based metrics did not differ across the five CA1 sessions (Kruskal-Wallis: isolation distance, χ2(4)=3.17, p=0.53; L-ratio, χ2(4)=2.81, p=0.59). Refractory-period violations differed across sessions (χ2(4)=14.33, p=0.006) but remained low throughout (median 0.2% of ISIs <2 ms).

**Figure 4.**
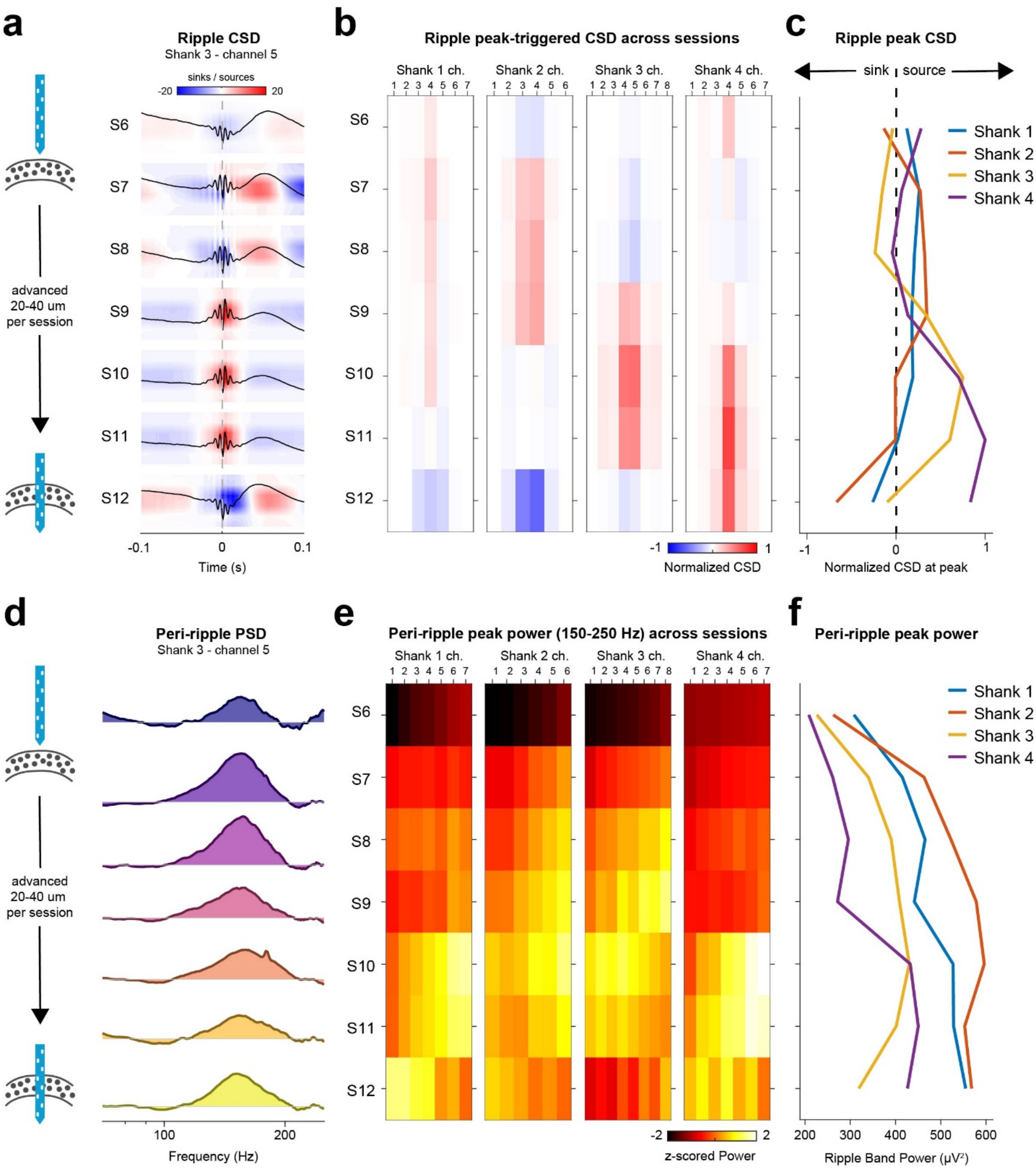
Tracking probe advancement across sessions using hippocampal ripples as a physiological reference. **(a)** A 4-shank silicon probe was slowly advanced 20-40 μm after each session (S6-S12) via the μDrive. The probe was positioned in the corpus callosum during session 6 and was included for comparison with the subsequent sessions where the probe traversed the CA1 pyramidal layer. Advancement across the dorsal hippocampal CA1 pyramidal layer was monitored using the laminar current-source density (CSD) profile across each shank during sharp wave-ripples. The average ripple-triggered CSD (± 100 ms centered on ripple peak) and broadband LFP (black) are shown for each session from channel 5 on shank 3. Sinks are blue, sources are red. **(b)** Channel-by-session heatmaps of the average ripple peak-triggered CSD for each shank. CSD values were normalized globally across shanks and sessions. The transition from a prominent source in the CA1 mid-pyramidal layer to a sink marks each shank’s entry into the stratum radiatum. **(c)** Trajectories of normalized peak-triggered CSD values from a representative channel on each shank across sessions. **(d)** Z-scored peri-ripple power spectral density (PSD; 70-250 Hz) plots across sessions (channel 5, shank 3). Power spectra were computed from LFP snippets (± 0.5 sec) centered on ripple peaks via the multitaper method (DPSS tapers, NW = 3) and averaged across events. The aperiodic fit was estimated with FOOOF and subtracted from the raw PSD. **(e)** Channel-by-session heatmaps of z-scored ripple-band (150-250 Hz) peak envelope power per shank, layout as in **b. (f)** Cross-session trajectories of mean raw ripple-band power from the same representative channels on each shank as in **c**.

Prior to the initial implantation of the probe, benchtop calibration was performed to determine the step size resolution of the motorized μDrive at the device’s full voltage range (150 V). Under these conditions, ascending movements resulted in 2.1 μm/step while descending movements resulted in a 2.4 μm step size. Therefore, across the seven sessions recorded in the dorsal hippocampus, wherein five 20-step advances were performed across sessions, the estimated distance covered by the probe is 240 μm (2.4 μm x 20 steps x 5 inter-session periods). The total probe advancement can also be estimated based on established electrophysiological landmarks during hippocampal SPW-Rs. The average hippocampal CSD profile during SPW-Rs shows a current sink in the stratum oriens, driven by ipsilateral CA2 and contralateral CA3 inputs (Oliva et al. 2016), and a dominant sink in the stratum radiatum (Ylinen et al. 1995). Previous studies using high-density silicon probes with laminar coverage of the dorsal hippocampus in mice indicate the distance between the stratum oriens and stratum radiatum is ∼150-225 μm (Paleologos et al. 2025), depending on the reference positions used within these layers. Thus, the LFP-based (150-225 μm) and calibration-based (240 μm) estimates of the total probe advancement across the CA1 pyramidal layer are in agreement.

## Discussion

We demonstrate that the inchworm robotic μDrive can be successfully recovered after multi-week use in a mouse and subsequently reused in a rat, with straightforward probe cleaning between implantations. The μDrive’s reusability directly addresses one of the most significant practical barriers in systems neuroscience: the cost of silicon probes. Because probe recovery is increasingly common (Chung et al. 2017; Vöröslakos et al. 2021a), pairing it with a reusable motorized drive extends the cost savings further, reducing not only material cost but also the time and effort associated with preparing a new drive for each animal.

A key advantage of motorized over manual advancement is the elimination of experimenter-induced mechanical disturbance at the moment of probe repositioning (Valero and English 2019). Manual screw-turning introduces unpredictable torques and vibrations that can abruptly displace the probe tip, causing local tissue injury and potential unit loss even when the intended step is small. Automated stepwise control, as implemented here, decouples the experimenter entirely from probe movement during repositioning, allowing slow, reproducible advancement. This method likely minimizes tissue disruption (Fiáth et al. 2019) and is especially important for long-term recordings, where the cumulative effect of repeated manual adjustments can degrade recording quality over days. However, future studies are required to characterize differences in the expression of markers relating to tissue injury or inflammation for traditional implantation strategies compared to our robotic approach.

A practical advantage of this controlled motility is the ability to use electrophysiological signatures as real-time depth landmarks without interrupting the experimental workflow. The transition from corpus callosum (identified by the absence of spiking activity below the neocortex) to the CA1 pyramidal layer, marked by the emergence of robust multi-unit firing and SPW-R oscillations, provided a reliable physiological coordinate system in both the mouse and rat. The progressive decline in unit yield and waveform amplitude observed across neocortical sessions, with a concurrent stable noise floor, further illustrates how electrophysiology alone can disambiguate depth-related changes from electrode deterioration: the pattern is precisely what would be expected as the probe transitions from active cortical tissue into white matter, confirming that the observed unit yield trajectory reflects biology rather than device failure.

Once the probe reached the CA1 pyramidal layer, recording quality was stable and spatially reproducible across multiple days and shanks. Peri-ripple CSD laminar profiles and power spectra largely converged on consistent patterns anchored to the pyramidal cell layer, providing evidence of reliable targeting. This multi-session reproducibility is a prerequisite for many LFP-based and population-level analyses of hippocampal circuit dynamics—such as tracking the same cell assemblies across sleep–wake cycles or examining how ripple-associated reactivation evolves with learning—and demonstrates that the μDrive can support these experimental designs.

It is worth situating the μDrive strategy relative to the fixed, chronic implant approach increasingly popularized by Neuropixels probes. The two are complementary rather than competing: the μDrive maximizes single-unit yield per session by repeatedly sampling fresh brain tissue, while Neuropixels chronic implants maximize spatial coverage and simultaneity across regions within a single recording epoch. Choosing between them depends on experimental objectives. A rigorous head-to-head comparison of unit isolation quality, signal-to-noise ratio, and long-term yield across these platforms remains an important goal for the field.

The design of the controller (including the PyQt GUI and the ability to operate multiple drives in parallel from a single piezo) lowers the engineering barrier for adoption. Labs without dedicated hardware expertise can use the system using 3D-printed parts and off-the-shelf components, which could meaningfully broaden access to automated probe positioning.

Our study establishes proof-of-concept for the robotic μDrive as a reusable, motorized silicon probe positioning system across two species. The modular base design and parallel GUI control already support multi-probe configurations for simultaneous multi-region recordings, and future work will leverage this capability to examine cross-regional circuit dynamics in freely moving animals. Systematic characterization of single-unit yield as a function of step size and advancement speed will further optimize the recording protocol; while testing across additional probe geometries will establish the generality of the approach. The long-term reliability of the wax-clamp mechanism across many repositioning cycles is an interesting engineering question in its own right, and one that the design makes straightforward to address. Taken together, the μDrive platform offers a practical and adaptable solution for chronic electrophysiology in rodents, achieving high single-unit yield per channel in cortex and CA1.

## Acknowledgments

The authors thank Hector Garcia Estrada, Jessica Espinoza, Drew Hamilton, and Dhairya Upadhyay for early control setups, Shane Guillory for advice on electronics, and Prof. Shy Shoham for his guidance and support. This work was supported by the National Institutes of Health grant 1R01NS113782-01A1.

## Notes

https://github.com/npaleologos/Robotic_microdrive

### Competing Interest Statement

The authors have declared no competing interest.

